# SCapyNetworks: a webserver for single cell transcriptomics data analysis pipeline for inferring gene regulatory networks

**DOI:** 10.64898/2026.11.30.768344

**Authors:** Sulagna Basu, Tamalika Das, Syona Tiwari, Rajiv Kumar Mishra, Vikash Pandey, Rakesh Pandey

## Abstract

**Summary:** Analysis of single-cell transcriptomics data (scRNA-seq) provides insight into cellular heterogeneity and cell type-specific variation in gene expression patterns. However, inference of the underlying gene regulatory network is often less investigated. Also, existing tools for single-cell data analysis often require significant computational expertise and cover only limited parts of the analytical pipeline. Here we present SCapyNetworks, a web-based platform and standalone tool that integrates single-cell RNA-seq (scRNA-seq) data analysis steps, from preprocessing and differential gene expression analysis to gene regulatory network (GRN) inference. Designed to be intuitive and easily accessible, our tool simplifies the analysis of diverse single-cell datasets. The key features of our tool, its implementation, and a demonstration of its utility through a representative use case are presented here.

**Availability:** SCapyNetworks is freely available at **https://scapy.qsblab.in/scapynetworks/ and https://scapynetworks.serve.scilifelab.se/scapynetworks/**. The source code is available at https://github.com/vpandey-om/scapynetworks.

## Introduction

Single-cell RNA sequencing (scRNA-seq) has revolutionised our understanding of cellular heterogeneity, enabling the characterisation of rare cell types, lineage trajectories, and dynamic gene expression at single-cell resolution ((Cheng et al., 2023),(Deng et al., 2014),(Jovic et al., 2022), (Kester & van Oudenaarden, 2018)). Increase in the availability of scRNA-seq containing hundreds and thousands of cells, the scale and complexity of analyses have surged, placing heavy demands on computational resources, expertise and workflow integration. Traditional analysis frameworks such as Seurat (R) (Satija et al., 2015) and Scanpy (Python) (Wolf et al., 2018) implement standard protocols for preprocessing, dimensionality reduction, clustering, differential expression, and visualisation – yet require substantial programming expertise and familiarity with command-line environments. This poses a barrier for many experimental biologists, limiting accessibility and reproducibility across research groups.

A variety of web-based platforms have been developed to make single-cell analysis more accessible. General-purpose tools such as ICARUS (Jiang et al., 2022), Cellenics, Nygen Analytics, and Shaoxia (Wei et al., 2024) emphasise streamlined preprocessing and clustering. Others are optimised for niche functions — for example, SingleCAnalyzer (Prieto et al., 2022) focuses on enrichment analyses, SC1 (Moussa & Mandoiu, 2021) on immune repertoire and cell cycle estimation, ASAP (Gardeux et al., 2017) on collaborative use, and scType on automated annotation. Tools such as scRNA-Explorer (Baltsavia et al., 2024), scQuery (Alavi et al., 2018), CHARTS (Bernstein et al., driven platforms Cerebro (Hillje et al., 2020), Alona (Franzén & Björkegren, 2020), Seurat v3 Wizard, MultiApp) provide GUI access but largely replicate existing pipelines. Also, iS-CellR and SC Appyters demonstrate technically correct implementations but require Docker or result in long runtimes. Recent version of ICARUS provides an expanded workflow including integration of multiple datasets as well as using SCENIC for gene regulation-based analysis. However, despite this diversity, several key limitations become evident. Existing platforms remain fragmented: most cover only the early steps of the analysis, some suffer from technical barriers (such as Docker setup, processing delays, unstable links), and only few of the tools integrate functional gene regulatory network (GRN) inference into their workflows. This absence is critical, as GRN inference links observed differential expression to upstream regulatory drivers — a crucial step in understanding cell identity and behaviour. Currently, inferential tools such as SCENIC (Aibar et al., 2017), GENIE3 or CellOracle (Kamimoto et al., 2023) must be run separately in command-line environments, which adds complexity and limits reproducibility. Also, visualization of the gene regulatory networks is not yet explored and implemented.

To overcome these limitations, we have developed SCapyNetworks, a lightweight, integrated, no-code web-based platform for conventional single-cell transcriptomic data analysis with GRN inference and network exploration (Figure 1 A). Our intuitive and technically robust tool enables users to perform end-to-end analysis—from preprocessing and quality control through clustering, dimensionality reduction, and differential expression, to gene regulatory network inference and analysis—entirely within a graphical user interface. It leverages Scanpy for preprocessing and clustering, CellOracle for GRN construction and simulation, and integrates Plotly and Cytoscape for dynamic data visualisation and interactive network exploration. Unlike existing tools, which require coding expertise, separate data preparation, or third-party GRN tools, our platform offers a unified, code-free solution that supports a wide variety of single-cell datasets and workflows. In doing so, it addresses a pressing need in the field for accessible yet comprehensive single-cell data analysis tools capable of bridging gene expression and regulation within a single environment.

**Figure 1.**
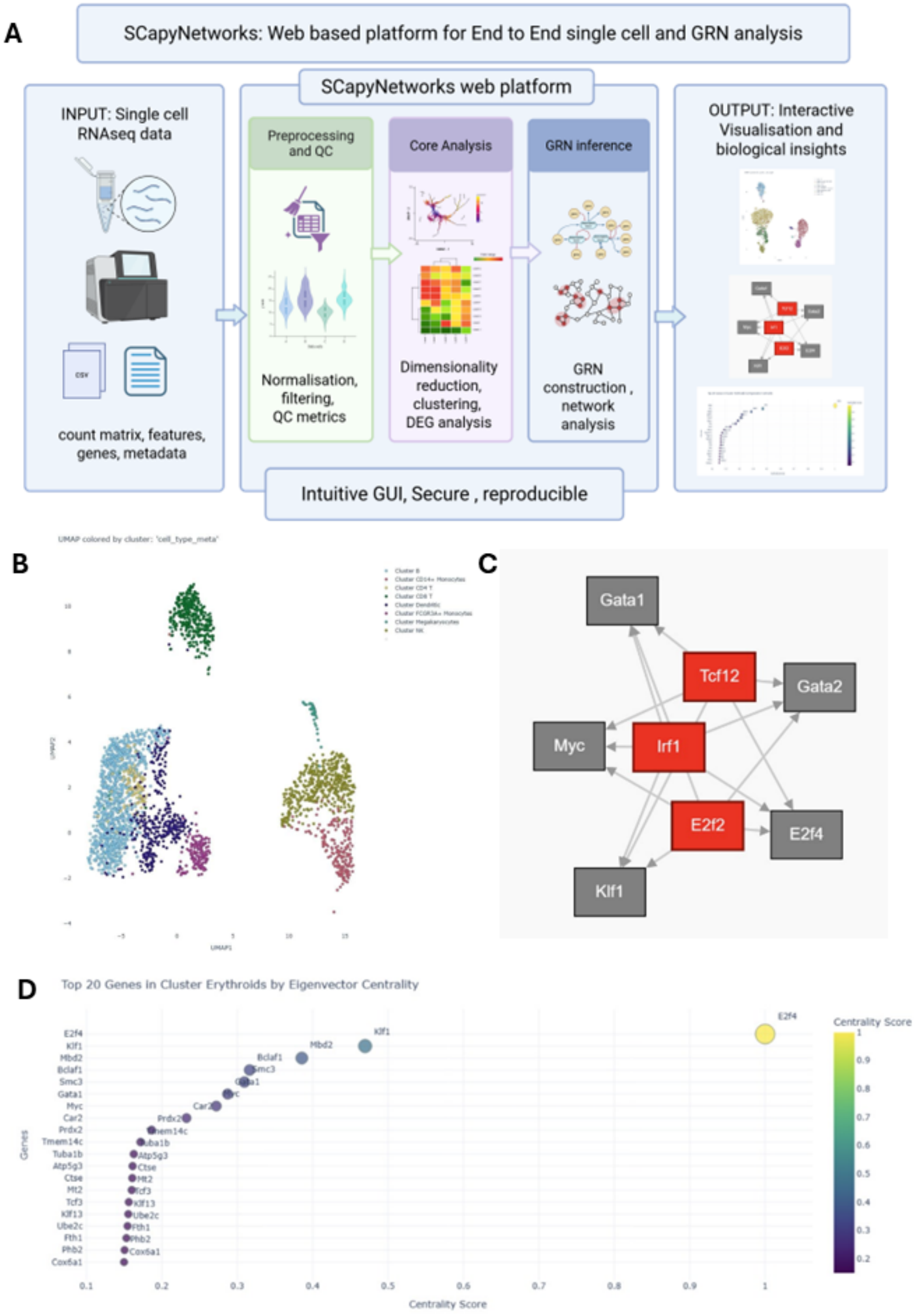
Overview of the single-cell analysis workflow and identification of cluster-specific transcriptional regulators. (A) Schematic overview of the SCapyNetworks. (B) UMAP visualization of the analysed single-cell dataset, showing the identified cell clusters. (C) Transcription factor (TF)–target regulatory network inferred from the dataset, highlighting regulatory relationships among TFs and their target genes. (D) Top 20 active genes/TFs identified in the analysed cluster based on inferred regulatory activity.

## Methods

### 2.1 Tool architecture

We implemented the frontend using Dash, which provided the foundation for building an interactive and responsive web-based dashboard. For visualisation, we further utilised Plotly (v3.0.1) to generate high-quality, interactive plots such as UMAP, PCA, violin plots, dot plots with zoom, hover, selection and annotation features for detailed data interrogation. To visualise complex regulatory networks, we embedded Cytoscape, enabling dynamic exploration of inferred GRNs, highlighting nodes and edges. The backend of our tool is built upon the scRNA-seq data pipeline from Scanpy. Our tool incorporates the core steps, including preprocessing (Quality Control, normalisation, and filtering), Dimensionality reduction (PCA, UMAP) and clustering, leveraging Scanpy’s AnnData structure for efficient handling of large-scale single-cell datasets (Supplementary Figure 1-3). For gene regulatory network construction, we integrated CellOracle, which combines scRNA-seq expression data with TF binding motif information. This allows the inference of base GRNs from public TF-binding databases, followed by refinement using the scRNA-seq input data.

### 2.2 Data input and preprocessing

Our tool accepts standard 10X genomics output Datasets (count matrices, features and barcodes) and processes them into AnnData objects. This data undergoes quality control where low-quality cells are filtered using min genes per cell, cells per gene, mitochondrial genes, UMI count, etc. Further data normalisation is performed through standard Scanpy methods (median, cpm), followed by log transformation.

### 2.3 Dimensionality reduction

Following preprocessing steps, our tool performs dimensionality reduction which begins with the Features selection step that identifies highly variable genes using Scanpy’s built-in methods (Vst approach) alongside mean_var and dispersion-based options. This is followed by Linear dimensionality reduction using Principal Component Analysis for initial feature compression that captures major axes of variation. Finally, the top principal components are used as input for non-linear dimensionality reduction, generating UMAP plots. Key parameters include the number of nearest neighbours and the minimum distance between points, allowing users to fine-tune the layout of the resulting embeddings to best reveal heterogeneity of the dataset.

### 2.4 Clustering

Our tool provides users with both Leiden and Louvain algorithms of clustering to systematically identify and characterise distinct cell populations. Further, a user-selectable parameter of resolution controls the granularity of the clustering outcome, allowing users to flexibly define the number and size of the clusters. A lower resolution value yields broader, more general cell groups, while higher resolution discerns finer, more specific cell subpopulations which will help resolve rare or transitional cell states. Cluster annotation can be performed on uploading a txt/csv file with metadata or cell-based marker gene list for the cell types.

### 2.5 Differential expression

Once clustering is performed, our platform enables the identification of marker genes that define distinct cell populations through Differential expression (DE) analysis. To accommodate diverse analytical needs, multiple DE methods are supported, including Wilcoxon rank-sum, logistic regression and t-test. Results are filterable based on statistical significance (p-value), log fold change and expression characteristics (prevalence amongst clusters).

### 2.6 GRN construction and visualization

The current implementation uses CellOracle to construct predictive GRNs from scRNA-seq data, enabling the inference of causal Transcription Factor (TF)-gene interactions. This approach utilises CellOracle’s inbuilt organism-specific base GRNs 12 model organisms, which integrate prior TF binding motifs from cis-regulatory databases to predict TF-gene interactions. Users can perform GRN inference on precomputed Leiden or Louvain clusters to investigate cluster-specific regulatory circuits. Users may adjust GRN sparsity through an alpha regularisation parameter, where higher values yield sparser networks with fewer, higher confidence interactions. A link filtering threshold (default value: 2000 links) further allows focusing on the most significant TF-target edges (Supplementary Figure 4). Other GRN inference approaches including SCENIC and GENIE3 are not currently implemented in the platform.

Our platform supports extensive downstream exploration and validation of GRNs through multiple interactive outputs. All inferred interactions are compiled into the Global Gene Network Inference Table, which is available for download. Users can filter this network based on custom gene sets (differentially expressed genes) to identify top TFs regulating the input genes. A summary table ranks TFs by multiple criteria, including the number of target genes (edges), percentage of total interactions, highest confidence link, smallest p-value and median regulatory effect size. Users can then select up to five TFs to visualise in the GRN subnetwork viewer, which uses Cytoscape.js to render interactive, customisable networks showing TF-target gene interactions. These subnetworks can be zoomed, rearranged and exported as high-resolution figures.

Alongside GRNs, our tool computes centrality metrics including Degree, Betweenness and Eigenvector centrality across the full network to identify hub regulators. Users can also explore individual TF activity across clusters through Dot plot visualisations, facilitating the identification of TFs with cluster-specific regulatory roles.

## Results

### 3.1 Demonstration of single cell analysis workflow using PBMC dataset

To validate the performance of the upstream single-cell analysis pipeline, we applied the platform to a widely used benchmark dataset consisting of approximately 3,000 peripheral blood mononuclear cells (PBMCs) as well as Mouse cochlear maturation data generated using the 10x Genomics platform (Xu et al., 2022) . These datasets were used to cover multiple organisms to standardize our tool.

The raw dataset (matrix, features and barcodes) was uploaded directly into the web platform and processed using the default pipeline parameters that match the reference workflow. Quality control filtering removed cells with fewer than 200 detected genes, cells with greater than 5% mitochondrial gene content, and genes expressed in fewer than three cells. Following filtering, gene expression values were normalised using library-size normalisation and log-transformed to ensure comparability across cells.

Highly variable genes were then identified using the variance stabilizing transformation (VST) method, retaining the top 2,000 variable genes for downstream analysis. Principal component analysis was subsequently applied to compress the dataset into lower-dimensional features, which were used to construct a k-nearest neighbour graph. Non-linear dimensionality reduction using UMAP was performed with 15 nearest neighbours and a minimum distance parameter of 0.5.

The resulting UMAP embedding reproduced the global structure observed in the benchmark analysis, clearly separating major immune cell populations. Distinct clusters corresponding to major PBMC cell types including CD14^+^ monocytes, B cells, T cells and natural killer (NK) cells (Figure 1 B) and mouse cochlear cell types including immune cells, Endothelial and Epithelial cell, Hair cell (mixed), Schwann cell/glia, Spiral ganglion neuron Stria vascularis etc. (Supplementary Figure 6) were observed, consistent with the reference analysis.

### 3.2 Demonstration of gene regulatory network inference

To evaluate the biological relevance of the gene regulatory network (GRN) inference module, we analysed a mouse haematopoiesis dataset (Paul et al., 2015), focusing on reconstruction of the erythroid lineage regulatory network. Network inference was performed using the integrated CellOracle framework with parameters closely matching the reference tutorial (Figure 1 C).

The analysis successfully identified key transcription factors associated with erythroid lineage specification. In particular, the transcription factor E2f4 was identified as the top-ranked regulatory gene based on eigenvector centrality, matching the result obtained in the reference CellOracle workflow (Figure 1 D, Supplementary Figure 5). Additional regulators associated with erythropoiesis—including Klf1 and Gata1—were also recovered among the top-ranked transcription factors.

The platform reproduced the top regulatory genes identified in the benchmark analysis, including the most biologically relevant drivers of erythroid differentiation. These findings demonstrate that the platform not only replicates standard single-cell preprocessing pipelines but also reliably captures biologically meaningful regulatory relationships.

## Conclusion

We present a comprehensive and user-friendly web-based tool that significantly lowers the barrier to entry for single cell transcriptomic analysis. By integrating the entire pipeline from quality control to gene regulatory network construction, the platform provides an accessible workflow for users with limited programming experience. It is particularly suited for research for researchers who seek rapid, reproducible and insightful analyses without delving into complex code or command-line based tools/packages. Future development will focus on addressing certain limitations including consideration of other GRN inference techniques, incorporating multi-omics data integration, improved scalability and the addition of collaborative features to support larger research workflows. In addition, we aim to address current methodological limitations, including improving the inference of directional regulatory relationships in gene regulatory networks, extending support for additional organisms for GRN construction, and expanding cluster annotation capabilities to enable more automated and biologically informed cell-type identification.

## Competing Interests

### Conflict of Interest

All authors declare no conflict of interest.

### Funding

SB acknowledges the Prime Minister Research Fellowship awarded by the Ministry of Education, Government of India, for financial assistance. VP acknowledges his research at Umeå University, supported by the Knut and Alice Wallenberg Foundation and the European Research Council (Grant agreement No. 788516). RP acknowledges the Department of Science and Technology, India, for the DST-INSPIRE Faculty Award, Banaras Hindu University for the Institute of Eminence seed grant, University Grant Commission, India, for the start-up grant and Indian Council of Medical Research for the Small Extramural Research Grant awarded to him.

### Data availability

Our tool SCapyNetworks is accessible at : https://scapy.qsblab.in/scapynetworks/ and https://scapynetworks.serve.scilifelab.se/scapynetworks/. The complete source code and documentation are available in the GitHub repository: https://github.com/vpandey-om/scapynetworks. All datasets used in this study are publicly available. The Human PBMC dataset generated using 10x genomics platform can be accessed at: https://cf.10xgenomics.com/samples/cell/pbmc3k/pbmc3k_filtered_gene_bc_matrices.tar.gz. The mouse haematopoiesis dataset is available through the Gene expression omnibus under accession number GSE72857 : https://www.ncbi.nlm.nih.gov/geo/query/acc.cgi.

## Notes

### Competing Interest Statement

The authors have declared no competing interest.

