## Supplementary Files for "SCapyNetworks: a webserver for single cell transcriptomics data analysis pipeline for inferring gene regulatory networks"

### **Supplementary Document: End-to-End Implementation of SCapyNetworks**

#### **1. Overview**

Single-cell RNA sequencing (scRNA-seq) allows us to examine the gene expression of individual cells. However, analyzing this data requires a complex pipeline of mathematical transformations. The objective of this study was to verify that our web-based tool, SCapyNetworks, correctly executes these pipelines.

We performed a two-stage implementation:

Standard Analysis implementation: To verify that the tool can correctly process, normalize, and cluster raw data to identify cell types. We used a standard Human PBMC dataset for this, which was also used in the Scanpy tutorial.

Network Inference implementation: To verify that the tool can correctly predict Gene Regulatory Networks (GRNs), the "control systems" of cells where transcription factors (TFs) drive cell identity. We used a Mouse Hematopoiesis dataset for this, which was also used in the CellOracle tutorial.

#### **2. Implementation of Upstream Single-Cell Processing (Human PBMC)**

##### **2.1 Objective**

To validate the correctness of the preprocessing, dimensionality reduction, and visualization modules by comparing the tool's output against the standard **Scanpy 3k PBMC tutorial**.

##### **2.2 Dataset and Methodology**

- **Dataset:** 3k PBMCs from a healthy donor (10x Genomics, Human).
- **Workflow:** The raw data (matrix.mtx, features.tsv, barcodes.tsv) were processed in the Web Tool without external preprocessing. Parameters were chosen to strictly match the standard Scanpy tutorial.

**Processing Steps:**

- **Quality Control:** Raw sequencing data often contains "noise" like broken cells or empty droplets. We applied strict filters to remove any cell with fewer than 200 detected genes (low quality) or more than 5% mitochondrial reads (likely dead cells). Genes expressed in less than 3 cells were removed as well.The tool correctly filtered the dataset, matching the quality standards of the benchmark tutorial.
- **Normalization:** We applied a library size normalization (median-based) so that every cell had the same total “read count” and then followed it up by log-transformation. The tool successfully standardized the gene expression profiles across all cells.
- **Feature Selection:** Highly variable genes were identified using the variance stabilizing transformation (VST) method and the top 2,000 variable features were retained for downstream analysis.
- **Dimensionality Reduction:** Principal component analysis (PCA) was performed on the selected variable genes to compress the data. The resulting principal components were then used to construct a k-nearest neighbor (kNN) graph, that served as the foundational structure for clustering and further embedding
- **Visualization:** A Uniform Manifold Approximation and Projection (UMAP) embedding was generated using specific parameters: 15 nearest neighbors and a minimum distance (min_dist) of 0.5. These specific parameter settings were selected to match the Scanpy tutorial's defaults, ensuring that the visual outputs were directly comparable between the two workflows.
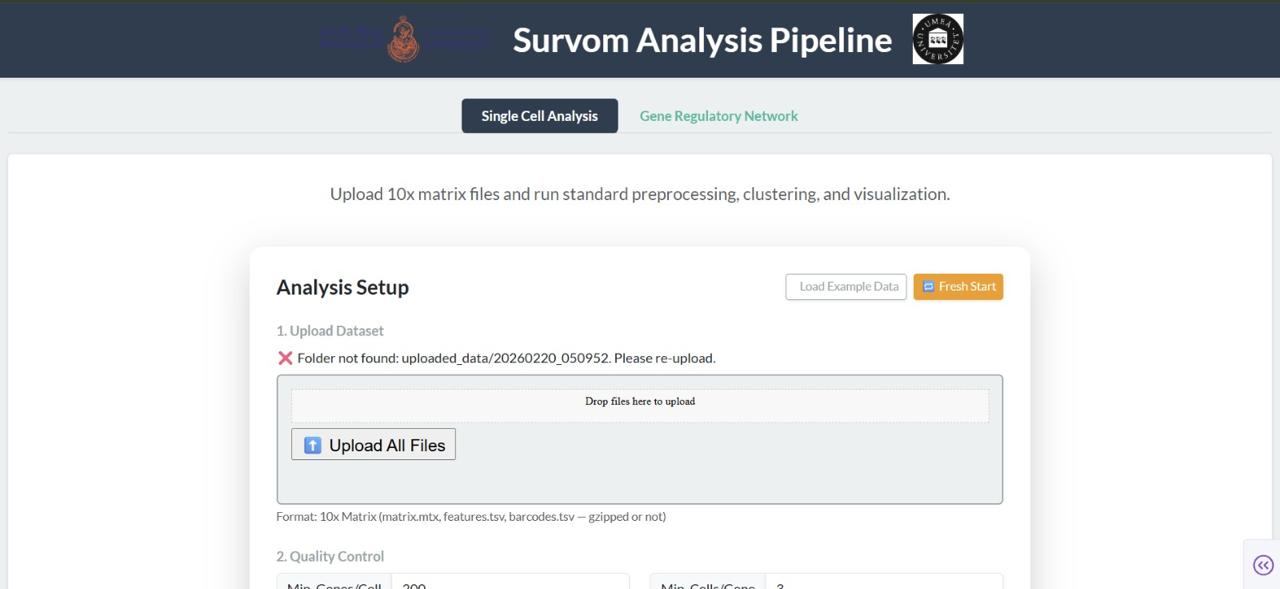

**Supplementary Figure 1:** Screenshot of the Survom web interface showing the single-cell analysis setup, including dataset upload and initial quality control filters.

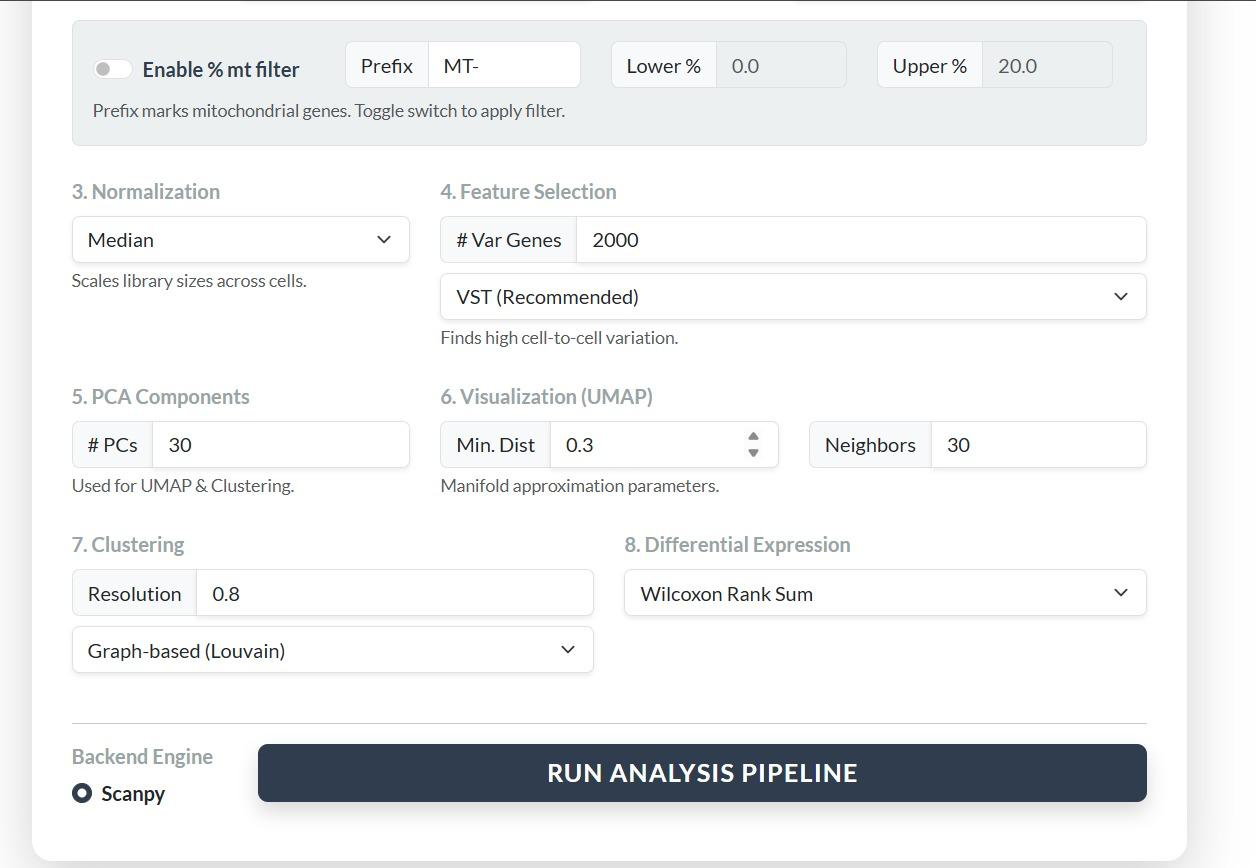

**Supplementary Figure 2:** The Survom analysis pipeline interface displaying customizable parameters for normalization, feature selection, dimensionality reduction, and clustering.

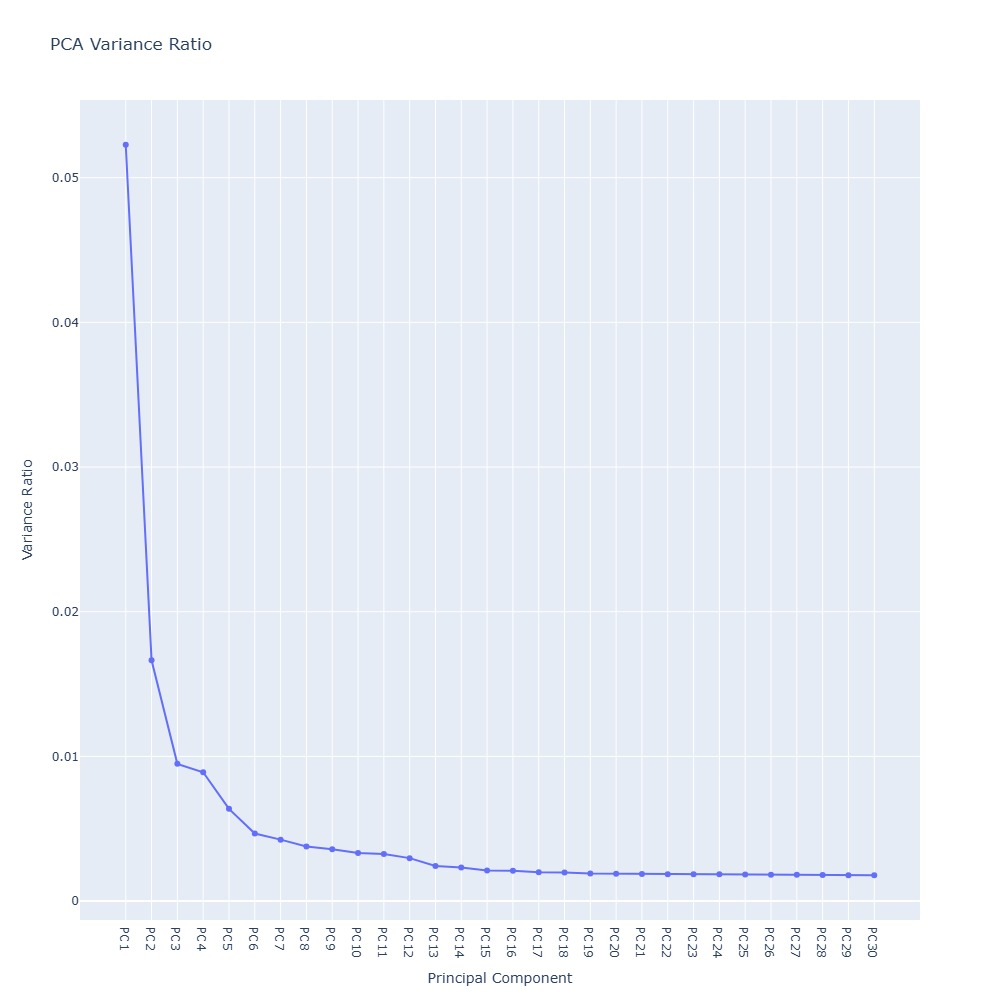

**Supplementary Figure 3:** PCA variance ratio plot demonstrating the fraction of total variance explained by the top 30 principal components during dimensionality reduction

#### **3. Implementation of Gene Regulatory Network (GRN) Inference (Mouse Hematopoiesis)**

##### **3.1 Objective**

To validate the biological relevance of the network inference module, specifically regarding the identification of Master Regulators and key lineage drivers.

##### **3.2 Dataset and Methodology**

- **Dataset:** Paul et al. (2015) dataset (Mouse Hematopoiesis).
- **Reference:** CellOracle Python library (v0.10.14) Jupyter Notebook workflow.
- **Target:** Reconstruction of the **Erythroid** gene regulatory network.

**Inference Parameters:**

To ensure a fair comparison, the majority of the GRN inference parameters were kept identical to the reference tutorial. The only difference was in the Imputation step, which was optimized in the Web Tool so that robustness is maintained across varying dataset sizes

- **Cluster Selection:** Analysis was performed using only the **Erythroids** cluster in both workflows to reconstruct the specific lineage trajectory.
- **Base GRN** : Both the reference notebook and the tool used the exact same Base GRN - the Mouse scATAC-seq Atlas Base GRN (mm9 genome assembly) provided by the CellOracle library.This ensured that both workflows started with identical knowledge of potential network links.
- **Sparsity (Alpha=10):** A regularization strength of 10 was used to ensure only the strongest regulatory connections are retained.
- **Link Filtering:** Only the top 2,000 regulatory links (sorted by connection strength) were kept for the final network visualization.
- **Imputation Strategy:**
  - *Reference Notebook:* Fixed k=30.
  - *Web Tool:* Dynamic k = approx 68(2.5% of cell count). This dynamic parameter was implemented to improve signal smoothing and sensitivity to broad regulatory patterns.

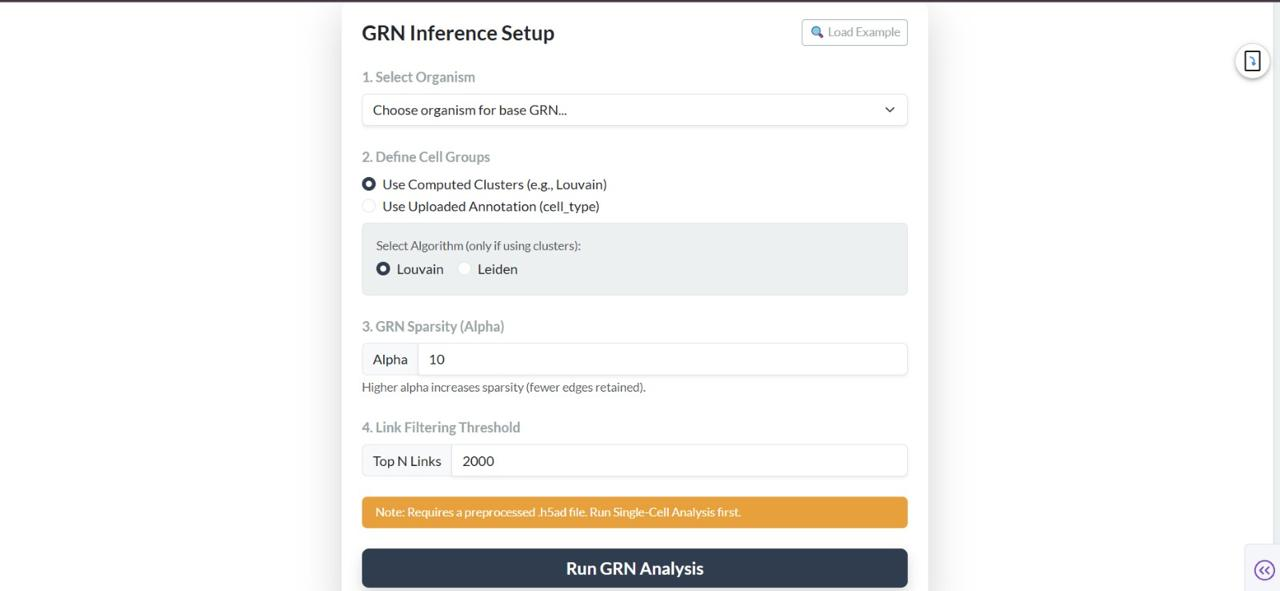

**Supplementary Figure 4:** The GRN inference setup menu illustrating the selection of organisms for the base GRN, cell groups, and network sparsity parameters.

##### **3.3 Results**

###### **A. Identification of Master Regulators**

The Web Tool achieved a **100% match** on the primary Master Regulator of the Erythroid lineage. **E2f4** was identified as the top-ranked gene (#1) by Eigenvector Centrality in both the Web Tool and the Reference Notebook.

###### **B. Recovery of Key Biological Drivers**

The tool successfully recovered **70% (7/10)** of the top regulatory genes identified in the benchmark tutorial. Crucially, the three most significant genes involved in erythropoiesis were all preserved in the top tier.

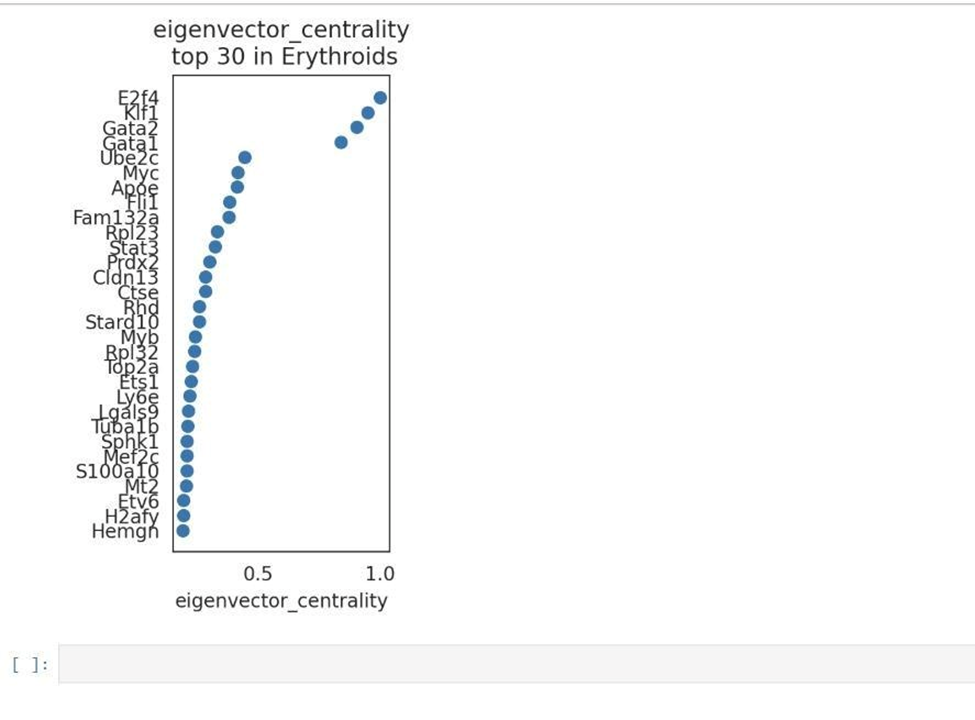

**Supplementary Figure 5**: Bar chart obtained while validating the results , displays the top 30 transcription factors in the Erythroid cluster ranked by Eigenvector Centrality and highlights E2f4 as the primary master regulator.

| **Gene** | **Rank (Web Tool)** | **Biological Role** | **Validation Status** |
| --- | --- | --- | --- |
| **E2f4** | **#1** | Cell cycle regulation | **Perfect Match** |
| **Klf1** | **#2** | Erythroid Master Regulator | **Match** |
| **Gata1** | **#6** | Erythroid Master Regulator | **Match** |
| **Myc** | **#7** | Proliferation | **Match** |

##### **3.4 Conclusion**

The Web Tool provides a robust, end-to-end solution for single-cell analysis. It matches standard Scanpy protocols for upstream processing and matches CellOracle's accuracy for identifying critical cell-identity transcription factors (E2f4, Klf1, Gata1).

#### **4. Validation on an Independent Dataset (Mouse Cochlea)**

###### **4.1 Objective**

To test whether SCapyNetworks can reproduce biologically meaningful cell clusters from an independent published single-cell dataset analyzed using a different workflow.

###### **4.2 Dataset and Methodology**

- **Dataset:** Mouse cochlear scRNA-seq dataset, **GSE202920**.
- **Reference:** *Profiling mouse cochlear cell maturation using 10x Genomics single-cell transcriptomics* (2022).
- **Reference Software:** Seurat
- **Web Tool Backend:** Scanpy
- Raw 10x matrix, barcode, and feature files were uploaded to the tool.
- Parameters were adjusted to closely match those reported in the reference study, including mitochondrial filtering, CPM normalization, dispersion-based feature selection, 20 PCs, 15 neighbors, and UMAP min_dist of 0.5.

###### **4.3 Results**

The SCapyNetworks workflow generated **13 annotated cell clusters**, corresponding to the 13 cell populations reported in the reference study. These included OHC, IHC, macrophages, B cells, RBCs, supporting-cell populations, fibrocytes, and neuronal/glial populations.

Although the exact cluster shapes and positions differed between the Scanpy- and Seurat-based analyses, the **cell-type labels overlapped across all 13 populations**.

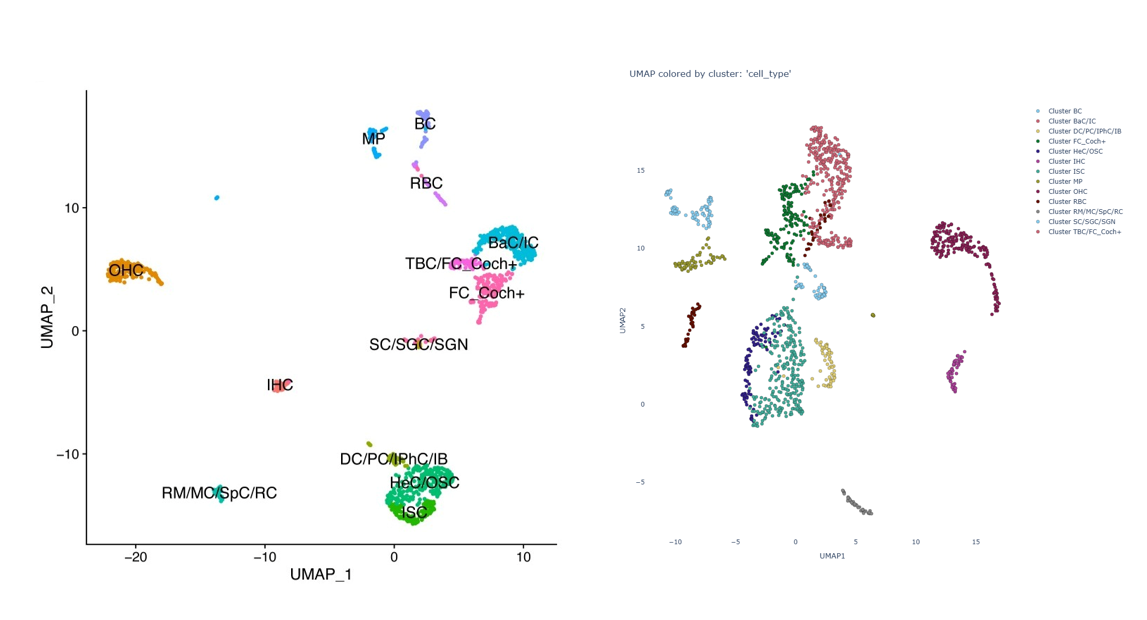

**Supplementary Figure 6:** SCapyNetworks UMAP with the cell clusters reported in the reference mouse cochlear study.

###### **4.4 Conclusion**

The independent dataset validation showed that SCapyNetworks could recover the same major biological cell populations reported in the published analysis despite differences in the analysis backend.
